# Autophagy deficiency aggravates tau pathology and leads to formation of tau fibrils, atrophies and memory impairment

**DOI:** 10.64898/2026.12.09.772512

**Authors:** Makoto Shimozawa, Sofia Miranda Fernandes, Johanna Mayer, Leonie Nitz, Evgenia Maria Krekoukia, Yuji Komaki, Athanasios Giantzaklidis, Liudmyla Tsiukalo, Jonas Bergquist, Marin Fujita, Lilly van den Busch, Delia-Denisa Dunca, Federico Picciau, Erik Berger, Shiho Sakai, Marina Chikaraishi, Luca Sartori, Per Nilsson

**Affiliations:** Department of Neurobiology, Care Sciences and Society, Division of Neurogeriatrics, Karolinska Institutet, Center for Alzheimer Research, Stockholm, Sweden; Bioimaging Center, Central Institute for Experimental Medicine and Life Science, Kawasaki, Japan; Analytical Chemistry, Department of Chemistry for Life Sciences – Biomedical Center, Uppsala University, Uppsala, Sweden

## Abstract

Tau pathology is a common neuropathological feature of several neurodegenerative diseases and, together with amyloid-β (Aβ) pathology, contributes to Alzheimer’s disease (AD). Mislocalization and hyperphosphorylation of tau promote the formation of intracellular neurofibrillary tangles (NFTs), a pathological hallmark of AD. Autophagy is a lysosomal degradation pathway that maintains cellular homeostasis by removing damaged organelles and toxic protein aggregates. In AD brains, autophagy is impaired, resulting in the accumulation of autophagic vacuoles in neurons and dystrophic neurites. To elucidate the role of neuronal autophagy in tau metabolism in vivo and to examine potential sex-dependent effects, we generated a tauopathy mouse model with excitatory neuron-specific autophagy deficiency by crossing Atg7 conditional knockout mice with human P301L tau transgenic mice. Tau pathology was evaluated at 6 months of age using immunofluorescence staining, biochemical analysis of sarkosyl fractions, electron microscopy, and phosphoproteomics. Autophagy deficiency increased tau pathology, promoted the accumulation of insoluble tau species, and enhanced tau fibril formation, with more pronounced effects in male mice. Furthermore, autophagy-deficient tauopathy mice exhibited increased astrogliosis, reduced dendritic spine density, and brain atrophies, indicating that autophagy deficiency exacerbates neurodegenerative changes associated with tau pathology. Behavioral analyses revealed reduced anxiety-like behavior in both sexes and impaired contextual memory in female mice. Collectively, these findings demonstrate a protective role for neuronal autophagy in limiting tau pathology and reveal sex-dependent effects of autophagy deficiency on pathological and functional outcomes in vivo.

## Introduction

Alzheimer’s disease (AD) brain is characterized by protein aggregates, including intra- and extracellular amyloid beta (Aβ) accumulation and intracellular neurofibrillary tangles (NFTs), which are insoluble aggregates containing hyperphosphorylated tau (Blennow, de Leon, & Zetterberg, 2006). The number of NFTs has been found to correlate with neuronal loss in AD patients (Gomez-Isla et al., 1997), and the degree of tau pathology highly correlates with cognitive decline (Bejanin et al., 2017). Interestingly, AD is highly heterogeneous with variation in pathology onset, progression, and clinical manifestation, with a higher prevalence in women than in men (Collaborators, 2022).

In most neurodegenerative disorders, including AD, the cellular waste management system autophagy is impaired. Autophagy is a self-digesting system that maintains cellular homeostasis by degrading damaged organelles and toxic protein aggregates. Autophagy initiates with the formation of a lipid bilayer structure called phagophore. After that, the phagophore sequesters cytoplasmic material to be degraded and then matures into an autophagosome. Finally, autophagosomes fuse with lysosomes, where the sequestered materials are digested by hydrolytic enzymes. In AD brains, autophagy impairment is seen by an accumulation of autophagic vacuoles in dystrophic neurites (Li, Liu, & Sun, 2017; Nixon et al., 2005). In line with autophagy dysfunction in AD, the autophagic adapter protein p62 has been found to colocalize with NFTs in human AD patients’ postmortem brains, suggesting impaired autophagic clearance of tau (Kuusisto, Salminen, & Alafuzoff, 2002).

Several studies using cell-based models of tauopathy have demonstrated that pathological tau is degraded through autophagy (Guo et al., 2016; Hamano et al., 2008; Krüger, Wang, Kumar, & Mandelkow, 2012; Y. Wang et al., 2009). Inhibition of autophagy promotes tau accumulation and aggregation, whereas activation of autophagy facilitates tau clearance. Autophagy appears to be particularly important for the removal of oligomeric and aggregated tau species, which may be less accessible to proteasomal degradation because of their size and conformation (Lee, Lee, & Rubinsztein, 2013). Intriguingly, autophagy not only contributes to tau degradation but may also participate in tau secretion. Multivesicular bodies (MVBs) can fuse with autophagosomes to form amphisomes, which may subsequently release their contents into the extracellular space. Consistent with this concept, several studies have implicated autophagy in tau secretion (Kang, Son, Baik, Yang, & Mook-Jung, 2019; Mohamed, Plouffe, Rémillard-Labrosse, Planel, & Leclerc, 2014). Thus, autophagy may influence tau pathology through both intracellular clearance and extracellular dissemination of tau species.

Based on these observations, pharmacological and genetic approaches to enhance autophagy have been explored in tauopathy models and have been shown to reduce tau pathology (Majumder, Richardson, Strong, & Oddo, 2011; Polito et al., 2014; H. Wang, Wang, Carrera, Xu, & Lakshmana, 2016). However, these approaches affect multiple cell types and pathways, making it difficult to determine the cell-autonomous role of autophagy in tau metabolism. Furthermore, although several studies have manipulated autophagy in neurons, tau expression and autophagy modulation were not always restricted to the same neuronal population. Consequently, the cell-autonomous contribution of neuronal autophagy to tau pathology in vivo remains incompletely understood.

In addition, sex differences in basal autophagic activity have been reported, with lower expression of several autophagy-related proteins in females than in males, and estrogen signaling has been proposed to suppress autophagy (Congdon, 2018). However, whether autophagy differentially regulates tau pathology in male and female brains remains largely unexplored.

To address these questions, we generated a tauopathy mouse model in which both human P301L tau expression and Atg7 deletion are targeted to the same population of excitatory forebrain neurons through CamKIIα-dependent systems. Using this model, we investigated how cell-autonomous autophagy deficiency influences tau pathology, phosphosignaling, neuroinflammatory responses, synaptic integrity, brain atrophy, and memory function in male and female mice.

## Materials and Methods

### Animals

To study the involvement of autophagy in tauopathy, *Atg7^flox/flox^* (M. Komatsu et al., 2005) x CamKII-*Cre* (Tsien et al., 1996) conditional knockout mice were crossed with rT2/T2 (Gamache et al., 2019) mice. The rT2/T2 mice were kindly provided by Karen Ashe and Michael Kobb at the University of Minnesota. The rT2/T2 mice express a human 4R0N tau transgene harboring a P301L pathogenic mutation downstream of a tetracycline operon-responsive element (Santacruz et al., 2005). The expression of the tau transgene is controlled by a tetracycline-controlled transactivator (tTA) under CAMKII promoter (Strain # 016198, The Jackson Laboratory) (Mayford et al., 1996). Mice were kept homozygous for the *Atg7^flox/flox^* and rT2/T2 tau, and heterozygous for CamKII-*Cre* and CAMKII-*tTA* alleles. Mice were housed under a 12-hour light-dark cycle and had *ad libitum* availability to food and water. Animal experiments were performed under the ethical permit number 12570-2021 and 12544-2026, approved by the Stockholm ethical committee.

### Behavioral analysis

Mouse behavior was assessed at 6-8 months of age. All experiments were conducted between 10:00 and 18:00 under white light. The animals were allowed to acclimate to the experimental room for 30 min before starting the experiment. The behavioral experiments were performed in the following order: open field (OF), elevated plus maze (EPM), rotarod test, Marble burying (MB), and fear conditioning (FC). All equipment was cleaned with 70% EtOH before testing an animal. Each behavioral test was recorded and analyzed using video tracking by EthoVision XT (Noldus).

#### Open field

Mice were placed in the center of 45 x 45 x 45 cm arena and allowed to explore freely for 5 min. Exploratory behavior was assessed based on the time a mouse spent in the arena’s 25 x 25 cm center area compared to the time at the border, the number of entries to the center, and the total distance traveled.

#### Elevated plus maze

The EPM consists of two closed arms measuring 37 x 6 cm and 15 cm high walls crossed by two open arms of similar size. The maze is elevated 40 cm above the ground, and mice were placed in the 6 x 6 cm center region and allowed to explore freely for 5 minutes. Animal behavior was assessed based on the number of entries in the open arms and the time spent in the open arms compared to closed arms.

#### Rotarod

The motor coordination of the mice was assessed using the Ugo Basile Rotarod (Varese, Italy). On the first day, mice were placed onto rotating cylinders between walls at a speed of 4 rpm for 5 min habituation. On the second day, mice were placed onto the rotating cylinders, and the latency time to fall was measured. Mice were tested three times with a 30 min rest interval on the rotarod with an accelerating speed from 4 to 40 rpm over 300 sec.

#### Marble burying

The marble-burying test was performed in a ventilated GR900 cage (floor area: 904 cm^2^) filled with approximately 5 cm of fresh wood-chip bedding. The bedding surface was flattened, and 20 glass marbles were arranged evenly in a 5 x 4 grid on top of the bedding. Mice were individually placed in the cage and allowed to explore freely for 30 min. At the end of the test, the number of buried marbles, defined as marbles covered by at least two-thirds of bedding, was recorded. Between tests, the bedding was replaced, and the marbles and cages were cleaned with 70% ethanol.

#### Fear conditioning

FC was performed as described previously (Eroli et al., 2021) in a TSE multi-conditioning soundproof chamber (TSE systems) containing a stainless-steel grid floor and a box with transparent walls. On the first day, a 20 x 20 x 40 cm square box was used as a context, and mice were habituated for 2 min. After a 30 sec conditioned 55 dB and 5 000 Hz sound stimulus, a mild foot shock of 0.3 mA and 2 sec duration was given to the mice. The combination of sound and shock was repeated three times with a 50-second interval time. On the second day, the mice were placed into the same chamber without sounds and shocks to investigate contextual fear memory. On the third day, the chamber was changed to a round box with a 20 cm diameter and height of 40 cm, and the grid floor was covered with a smooth, black surface. Additionally, the odor was changed by cleaning with hypochlorous water instead of 70% EtOH. The mouse was placed into the box to explore the new context for 2 min. Afterward; the cued fear memory was assessed by continuously presenting the mouse with the same sound stimulus as on day 1 for 2 min. The contextual and cued fear memory was represented as the time spent freezing, i.e., the absence of movement in the same area for > 2 sec and was determined using the TSE multi-conditioning software (TSE systems).

### CSF collection

The mice were anesthetized with 2-4% isoflurane and thereafter placed in a stereotaxic apparatus with a heating pad and a head angle of 135° from the body (n=15 male rT2/T2; n= 12 male Atg7 cKO x rT2/T2; n= 13 female rT2/T2; n= 11 female Atg7 cKO x rT2/T2). The skin was incised sagitally after fur removal. Under the microscope, subcutaneous tissue and muscles were gently separated to expose the dura mater. To reduce blood contamination, the exposed dura mater was cleaned using cotton swabs soaked in phosphate-buffered saline (PBS) and directly punctured with a 27-gauge needle, avoiding visible blood vessels. A glass capillary tube was positioned in a helping-hand stand for stabilization and placed directly in touch with the cisterna magna. CSF was subsequently collected and stored in low affinity Eppendorf tubes at −80° until further analysis.

### Brain dissection

For immunohistochemical and biochemical analyses, mice were anesthetized with isoflurane and transcardially perfused with PBS before brain collection. Brains designated for immunohistochemistry were immersion-fixed in 4% paraformaldehyde (HL96753, HistoLab). For biochemical analyses, the cortex and hippocampus were dissected and snap-frozen on dry ice for subsequent Western blot analyses.

For transmission electron microscopy, 6-month-old rT2/T2 and Atg7 cKO x rT2/T2 mice (n = 5 per genotype and sex) were deeply anesthetized and perfused with PBS followed by 4% formaldehyde. The left hemisphere was isolated and further fixed in 2% glutaraldehyde and 1% formaldehyde prepared in 0.1 M phosphate buffer.

For ex vivo magnetic resonance imaging (MRI), mice were anesthetized with isoflurane and perfused with 30 mL PBS followed by 30 mL of 4% paraformaldehyde containing 10% gadoteridol. After perfusion, heads were collected, and all extracranial soft tissues, including the lower jaw and external nasal structures, were removed. The skulls containing intact brains were post-fixed in 4% paraformaldehyde at 4°C for 24 h and subsequently stored in PBS containing 1% gadoteridol at 4°C until MRI acquisition.

### Immunohistochemistry

Formalin-fixed brains were dehydrated, embedded in paraffin, and sliced into 5 µm sections. Then, the slices were deparaffinized and rehydrated, and antigen retrieval was performed by boiling in the citrate buffer. Sections were blocked with 5% normal goat serum (NGS) (Cat. 16210-064, Thermo Fisher Scientific) in PBS with Tween-20 (PBS-T) for 30 min at room temperature. For double staining, sections were blocked and incubated overnight with anti-phospho-tau AT8 (1:250) (MN1020, Thermo Fisher Scientific) or anti-phospho-tau AT180 (1:100) (MN1040, Thermo Fisher Scientific) primary antibody diluted in 5% NGS in PBS-T at 4°C. On the following day, sections were incubated with Alexa Fluor 546-conjugated secondary antibody anti-mouse (1:200) (A11030, Thermo Fisher Scientific) diluted in 5% NGS in PBS-T for 1 h at room temperature. Following this, sections were blocked again and incubated with anti-p62 (1:500) (5114, Cell Signaling Technology), anti-Iba1 (1:1000) (018-28523, Wako), or anti-GFAP (1:500) (z0334, Dako) primary antibody diluted in 5% NGS in PBS-T at 4°C. On the following day, sections were incubated with Alexa Fluor 488-conjugated secondary antibody anti-rabbit (A11034, Thermo Fischer Scientific) diluted in 5% NGS in PBS-T for 1 h at room temperature. Nuclei were stained with Hoechst 33342 (1:500) (Cat. 62249, Thermo Fisher Scientific) diluted in PBS-T for 15 min at room temperature. After washing in PBS-T, the slices were mounted using ProLong Gold Antifade Mountant (Cat. P36930, Thermo Fisher Scientific). Fluorescence images were acquired using an automated slide-scanning microscope (SLIDEVIEW VS200, Olympus) and analyzed in Fiji software. Regions of interest (ROI) were defined for the hippocampus and cortex. Mean intensities were quantified by converting the images to 8-bit, setting the scale to 2.896 pixels/µm, and subtracting the image’s background using the rolling ball algorithm (radius: 100 pixels). For AT8 staining, NFT-like structures were identified by applying an intensity threshold of Min:35, Max:255 for male images, and Min:30, Max:255 for female images, with particles detected at a minimum size of 20 µm^2^, and circularity of 0.00-1.00, excluding edges. For AT180 staining, NFT-like structures were identified by applying an intensity threshold of Min:45, Max:255 for male images, and Min:70, Max:255 for female images, with particles detected at a minimum size of 8 µm^2^, and circularity of 0.00-1.00, excluding edges.

### Meso Scale Discovery (MSD) assay

Measurements of CSF t-tau, p-tau181, and p-tau217 were assessed on S-PLEX Neurology Panel 1 Kit (K15639S, MSD), MSD S-PLEX Tau (pT181) Kit (K151AGMS, MSD), and S-PLEX Tau (pT217) (K151APFS, MSD), respectively, in singlicates. Assays were performed according to the manufacturer’s instructions. Each plate was read on an MSD QuickPlex 120SQ multiplex reader, and electrochemiluminescence (ECL) signals were acquired and processed using the Discovery Workbench Desktop Analysis Software. The calibration curves used to calculate analyte concentrations were established by fitting the signals from the calibrators using a 4-parameter logistic (or sigmoidal dose-response) model with a 1/Y^2^ weighing. Absolute analyte concentrations (pg/ml) were determined from ECL by back-fitting to the calibration curve.

### Isolation of insoluble tau using sarkosyl fractionation

N-lauryl-sarcosine (sarkosyl) fractionation was performed to isolate hyperphosphorylated, aggregated sarkosyl-insoluble tau species, as previously described (Sahara et al., 2013). Brain tissue was homogenized in 10x volume of tissue weight TBS buffer (50 mM Tris, 274 mM NaCl, 5 mM KCl) supplemented with phosphatase (P0044, Sigma-Aldrich) and protease inhibitors (031M-C, GBiosciences) using a 2 cm^3^ glass/Teflon homogenizer at 800 rpm and debris was cleared by centrifugation at 22 000 rpm for 20 min at 4°C. The resulting supernatant was stored at −80°C as input fraction S1. The centrifugation pellet was further manually homogenized in 5x volume of tissue weight buffer B (10 mM Tris, 0.8 M NaCl, 10% sucrose, 1 mM EGTA, protease, and phosphatase inhibitors). After centrifugation at 22 000 rpm for 20 min at 4°C, the pellet was saved as P2, and the supernatant S2 was incubated with 1% sarkosyl at 37°C for 1 h while shaking at 500 rpm. Samples were centrifuged at 55 000 rpm for 1h at 4°C to obtain the sarkosyl-soluble fraction S3 and the sarkosyl-insoluble pellet P3. The pellet P3 was resuspended in ½ volume of tissue weight TE buffer (1 M Tris, 0.5 M EDTA) and supplemented with 4x Laemmli sample buffer containing β-mercaptoethanol. Samples were denatured at 60°C for 15 min before loading on an SDS-gel.

### Western blot

Western blot samples were prepared by sarkosyl fractionation. Samples were separated by 4–20% Tris-Glycine gels (5678095, Bio-Rad) and transferred to nitrocellulose membranes (12023945, Bio-Rad). Membranes were blocked in 5% skim milk in TBS-T and incubated with primary antibodies diluted in 5% BSA in TBS-T overnight at 4°C as follows: anti-phospho-tau AT8 (MN1020, Thermo Fisher Scientific), anti-phospho-tau AT180 (MN1040, Thermo Fisher Scientific), anti-phospho-tau AT180 (701056, Invitrogen) and anti-tau5 (MAB361, Millipore). After washing in TBS-T, membranes were incubated with the following secondary antibodies (1:10000) for 1 h at room temperature: IRDye 680RD Goat anti-mouse IgG (926-68070, LI-COR), IRDye 680RD Goat anti-rabbit IgG (926-68071, LI-COR), IRDye 800CW Donkey anti-mouse IgG (926-32212, LI-COR), or IRDye 800CW Donkey anti-rabbit IgG (926-32213, LI-COR). Images were acquired using Odyssey CLx (LI-COR), and band signal intensities were quantified using the Image Studio Lite software (LI-COR).

### Golgi-Cox staining

Golgi-Cox staining was performed on right hemispheres from 6-month-old WT, Atg7 cKO, rT2/T2, and Atg7 cKO x rT2/T2 mice using the FD Rapid GolgiStain Kit (FD NeuroTechnologies) according to the manufacturer’s instructions. Following transcardial perfusion with 4% paraformaldehyde, brains were removed and immersed in the impregnation solution for 15 days, followed by incubation in solution C for 4 days. Brain hemispheres were then frozen, sectioned coronally at 100 μm, mounted on gelatin-coated slides, developed, dehydrated, cleared in xylene, and coverslipped with Eukitt mounting medium.

Dendritic spine density was analyzed in CA1 pyramidal neurons of the hippocampal stratum radiatum. Only well-impregnated neurons with clearly identifiable dendritic morphology and minimal overlap with neighboring neurons were included. Spine density was quantified on secondary- to fifth-order apical oblique dendrites located 25-150 μm from the soma. Images were acquired at multiple focal planes using a Nikon Eclipse E800M microscope equipped with a 100x oil-immersion objective (NA 1.40) and a Nikon digital camera. Image stacks were combined into a single projection using Fiji (ImageJ, NIH). Dendritic length and spine numbers were manually quantified, and spine density was calculated as the number of spines per micrometer of dendritic length. Five to ten neurons per animal from at least two hippocampal sections were analyzed, with a minimum cumulative dendritic length of 300 μm per animal.

### Transmission electron microscopy

The samples were stepwise dehydrated in ethanol, followed by acetone and finally embedded in LX-112. Tissue processing and ultrathin sectioning were performed using a Leica EM UC7 ultramicrotome. Sections were counterstained with uranyl acetate and lead citrate prior to imaging. Ultrastructural analysis was conducted in the hippocampal CA1 region using an HT7800 transmission electron microscope (Hitachi), and micrographs were obtained at a primary magnification of 20,000x.

### Magnetic Resonance Imaging and volumetric analysis

Ex vivo MRI was performed in WT, Atg7 cKO, Tau, and Atg7 cKO x Tau mice (n = 6 per genotype and sex). For each scan, four crania (one per genotype) were wrapped in gauze, placed in 30 mL syringes filled with Fomblin (perfluorinated inert oil), and imaged overnight using a 9.4 T Bruker BioSpec MRI system (Bruker BioSpin). Images were acquired using a 3D gradient-echo sequence (50 x 50 x 50 μm resolution; matrix size 1024 x 512 x 512; TR = 30 ms; TE = 2.09 ms; flip angle = 60°).

MRI data were preprocessed using SPM12 (Wellcome Centre for Human Neuroimaging, London, UK). The Bregma was manually defined as the coordinate origin, and individual brain images were cropped and resliced into the same coordinate space as the study template. A study-specific mouse brain template was generated using the buildtemplateparallel.sh script implemented in Advanced Normalization Tools (ANTs) (Avants et al., 2011). A previously established mouse brain template aligned to the Allen Mouse Brain Atlas coordinate space (Hikishima et al., 2017) was used as the initial target image. Template construction was performed over six iterations using symmetric normalization (SyN) registration (Avants, Epstein, Grossman, & Gee, 2008). Regional brain volumes were quantified by atlas-based segmentation (Akaba et al., 2022). Anatomical labels defined in template space were transformed into each subject’s native space using the inverse nonlinear warp and inverse affine transformations generated during template construction. Label transformations were performed using antsApplyTransforms with nearest-neighbor interpolation to preserve discrete anatomical labels. The volume of each region of interest was calculated by multiplying the number of voxels assigned to each label by the native-space voxel volume.

### Phosphoproteomic analysis

Cortical tissues from 6-month-old male rT2/T2 and Atg7 cKO x rT2/T2 mice (n = 5 per genotype) were analyzed by quantitative phosphoproteomics at the Mass Spectrometry-Based Proteomics Facility, Uppsala University. Proteins were extracted in β-octyl glucopyranoside/urea lysis buffer, reduced, alkylated, and digested with trypsin using a filter-aided sample preparation (FASP) protocol. Peptides were labeled by stable isotope dimethyl labeling, with rT2/T2 and Atg7 cKO x rT2/T2 samples labeled using light (CH₂O) and heavy (CD₂O) formaldehyde, respectively. Corresponding labeled samples were mixed at a 1:1 ratio, purified by C18 solid-phase extraction, and enriched for phosphopeptides using TiO₂ affinity chromatography.

Phosphopeptides were analyzed in duplicate by LC–MS/MS using a Q Exactive Plus Orbitrap mass spectrometer (Thermo Fisher Scientific). Raw data were processed using MaxQuant (v2.1.0.0) against a combined mouse and human UniProt protein database. Carbamidomethylation of cysteine was specified as a fixed modification, whereas phosphorylation of serine, threonine, and tyrosine (STY), methionine oxidation, and deamidation of asparagine and glutamine (NQ) were included as variable modifications. Technical replicate ratios were averaged, and differential phosphorylation was assessed using a two-tailed paired t-test, with p < 0.05 considered statistically significant.

Volcano plots were generated in R using ggplot2. Phosphopeptides with an FDR < 0.05 and |log₂FC| > 0.5 were considered significantly altered in Volcano plots. Gene Ontology (GO) enrichment analysis was performed using clusterProfiler and org.Mm.eg.db, and protein-protein interaction networks were generated using STRING ((Szklarczyk et al., 2019)) (Szklarczyk et al., 2019).

## Statistical analysis

Statistical analyses were performed using GraphPad Prism, and data are presented as mean ± SEM. Normality was assessed using the Shapiro-Wilk test. Comparisons between two groups were performed using an unpaired t-test or Welch’s t-test for normally distributed data and the Mann-Whitney test for non-normally distributed data. Comparisons among multiple groups were performed using one-way ANOVA followed by Tukey’s multiple-comparisons test for normally distributed data, or the Kruskal-Wallis test followed by Dunn’s multiple comparisons test for non-normally distributed data. For experiments involving two independent variables, two-way ANOVA followed by Tukey’s or Šídák’s multiple comparisons test was used. Outliers were identified using the robust regression and outlier removal (ROUT) method (Q = 1%). The statistical tests used and sample sizes are indicated in the corresponding figure legends. The considered significance levels were: *p < 0.05; **p < 0.01; ***p < 0.001; ****p < 0.0001.

## Results

### Autophagy deficiency aggravates tau pathology in male mice

To investigate the role of autophagy in tau metabolism, we generated an autophagy-deficient tauopathy mouse model by crossing *Atg7^Flox/Flox^*; CamKII-*Cre* mice with human P301L tau transgenic; CamKII-*tTA* (rT2/T2) mice. This strategy enabled a concomitant and selective deletion of Atg7 and expression of mutant human tau in excitatory forebrain neurons.

To confirm autophagy deficiency and assess its effect on tau pathology, brain sections from 6-month-old male rT2/T2 and Atg7 cKO x rT2/T2 mice were immunostained for p62/SQSTM1 and phosphorylated tau. p62 is a cargo receptor that facilitates the autophagic degradation of ubiquitinated substrates and is continuously degraded through autophagy. Therefore, autophagy dysfunction leads to the accumulation of p62 proteins. Consistent with effective autophagy deletion, robust p62 accumulation was observed in Atg7 cKO x rT2/T2 brains (Figure 1A).

**Figure 1:**
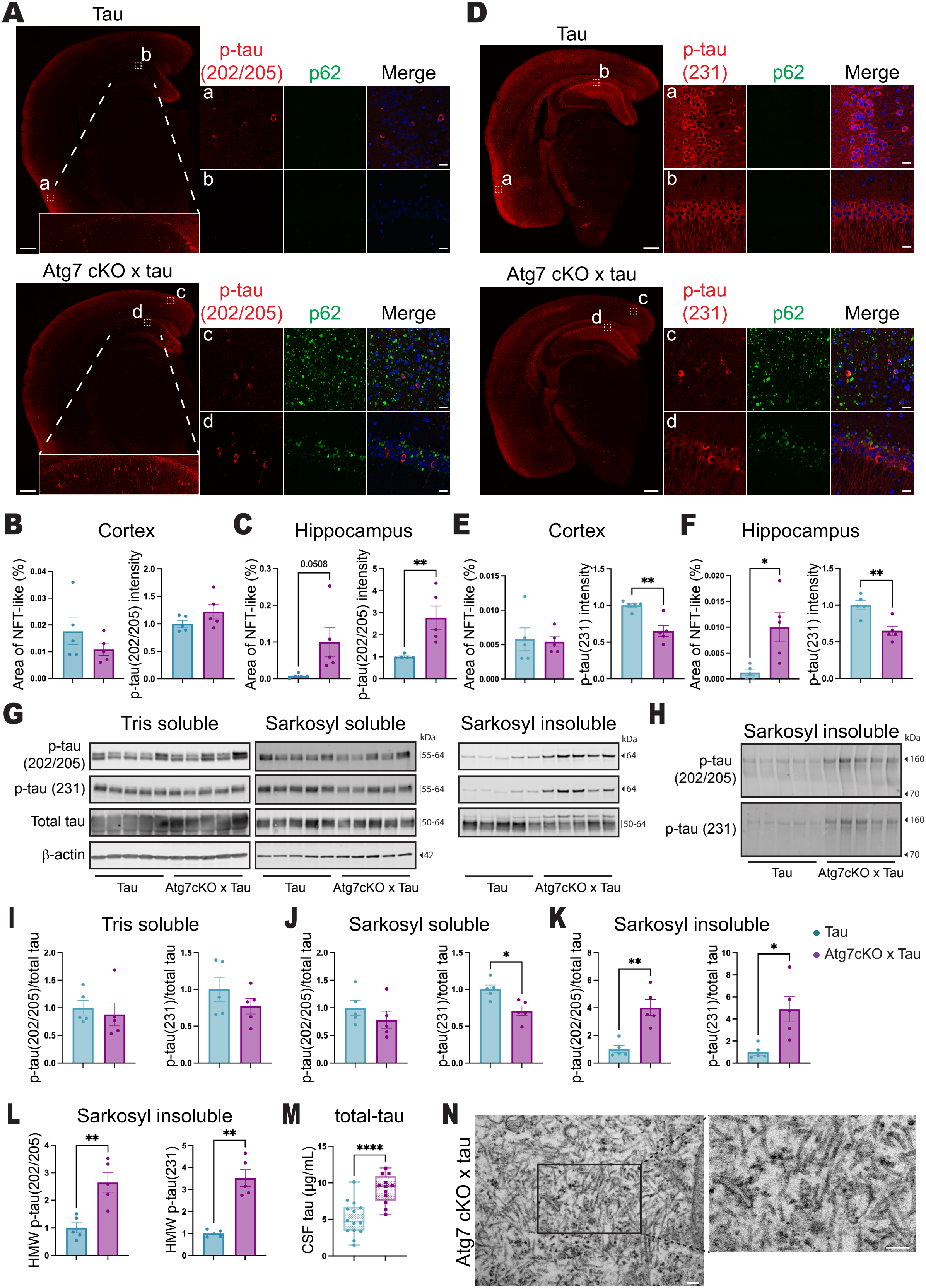
Autophagy deficiency aggravates tau pathology in male mice at 6 months of age. Male tau transgenic (rT2/T2) and Atg7 cKO x rT2/T2 mice were analyzed at 6 months of age. **A:** Immunofluorescence staining for p-tau(S202/T205) and p62 in the cortex (a,c) and hippocampus (b,d). Nuclei were counterstained with Hoechst 33342 (blue). Scale bars: 500 µm in whole-brain images, 20 µm in higher-magnification images. **B-C:** Quantification of p-tau(S202/T205)-positive NFT-like area (%) and immunofluorescence intensity in the cortex (B) and hippocampus (C). **D:** Immunofluorescence staining for p-tau(T231) and p62 in the cortex (a,c) and hippocampus (b,d). Nuclei were counterstained with Hoechst 33342 (blue). Scale bars: 500 µm in whole-brain images, 20 µm in higher-magnification images. **E-F:** Quantification of p-tau(T231)-positive NFT-like area (%) and immunofluorescence intensity in cortex (E) and hippocampus (F). **G-H:** Western blots of tris-soluble, sarkosyl-soluble, and sarkosyl-insoluble fractions probed for p-tau(S202/T205), p-tau(T231), and total tau. **I-L:** Quantification of p-tau(S202/T205)/total tau and p-tau(T231)/total tau ratios in the tris-soluble (I), sarkosyl-soluble (J), and sarkosyl-insoluble (K) fractions, as well as high-molecular-weight (HMW) tau species detected in the sarkosyl-insoluble fraction (L). **M**: Total tau concentration (µg/mL) in CSF from male rT2/T2 and Atg7 cKO x rT2/T2 mice. One outlier was excluded from rT2/T2 group using the ROUT method (Q = 1%). **N**: Transmission electron micrograph showing fibrillar structures in the hippocampal CA1 pyramidal cell layer of a male Atg7 cKO x rT2/T2 mouse. Scale bars: 0.1 µm. Data are shown as mean ± SEM and represent n=5 animals per genotype, unless otherwise indicated. For panel M, n = 12-14 mice per genotype. Statistical analyses were performed using an unpaired t-test, Welch’s t-test, or Mann-Whitney test with significance levels of: *p < 0.05; **p < 0.01; **** p < 0.0001.

Tau pathology was first evaluated using the AT8 antibody, which recognizes tau phosphorylated at Ser202/Thr205 [p-tau(S202/T205)], a characteristic marker of paired helical filament (PHF) tau. p-tau(S202/T205)-positive neuronal cell bodies were detected in both rT2/T2 and Atg7 cKO x rT2/T2 mice, indicating the presence of pre-neurofibrillary tangles (pre-NFTs) and/or NFTs (Figure 1A). Notably, p-tau(S202/T205) immunofluorescence intensity was significantly increased in the hippocampus of Atg7 cKO x rT2/T2 mice compared with rT2/T2 mice (Figure 1B-C). Quantification showed a trend toward an increased NFT-like area (p = 0.0508) in Atg7 cKO x rT2/T2 mice (Figure 1B-C). In contrast, AT8-positive staining was not detected in age-matched WT or Atg7 cKO mice (data not shown).

We next assessed tau phosphorylation at Thr231 [p-tau(T231)] using the AT180 antibody. In rT2/T2 mice, p-tau(T231) immunoreactivity was broadly distributed throughout neuronal soma and neurites in both the cortex and hippocampus (Figure 1D). In contrast, p-tau(T231) staining in Atg7 cKO x rT2/T2 mice was localized to neuronal cell bodies and punctate structures (Figure 1D). Although the overall p-tau(T231) immunofluorescence intensity was reduced in Atg7 cKO x rT2/T2 mice compared with rT2/T2 mice (Figure 1E-F), the distinct staining pattern suggests altered biochemical properties of phosphorylated tau. This indicates that p-tau (T231) may exist predominantly in a more soluble form in rT2/T2 mice, whereas it preferentially accumulates as insoluble aggregates in Atg7 cKO x rT2/T2 mice. Consistent with this interpretation, p-tau(T231) immunostaining revealed an increased NFT-like area in the hippocampus of Atg7 cKO x rT2/T2 mice (Figure 1E-F). In addition, both p-tau(S202/T205) and p-tau(T231) partially colocalized with p62-positive inclusions in neurons of Atg7 cKO x rT2/T2 mice (Figure 1A,D).

To biochemically validate these histological findings, we performed sarkosyl fractionation of brain homogenates from rT2/T2 and Atg7 cKO x rT2/T2 mice (Figure 1G). The ratios of p-tau to total tau were comparable between genotypes in the Tris-soluble and sarkosyl-soluble fractions, with the exception of the p-tau(T231)/total tau ratio in the sarkosyl-soluble fraction, which was reduced in Atg7 cKO x rT2/T2 mice (Figure 1I-J). In contrast, both p-tau(S202/T205) and p-tau(T231) were significantly increased in the sarkosyl-insoluble fraction from Atg7 cKO x rT2/T2 mice (Figure 1K). Higher-molecular-weight (HMW) phosphorylated tau species, reaching approximately 160 kDa and potentially representing oligomeric tau assemblies (dimers and trimers), were also detected in the insoluble fraction (Figure 1H). Both HMW p-tau(S202/T205) and HMW p-tau(T231) species were significantly elevated in Atg7 cKO x rT2/T2 mice. Together, the reduction of soluble p-tau(T231) accompanied by increased insoluble monomeric and HMW p-tau(T231) supports a shift toward aggregation-prone tau species in response to autophagy deficiency, consistent with the altered p-tau(T231) staining pattern observed histologically.

Increased tau pathology in autophagy-deficient tau mice prompted us to measure tau species in cerebrospinal fluid (CSF). Indeed, total tau levels were significantly increased in the CSF of Atg7 cKO x rT2/T2 mice, whereas p-tau(217) and p-tau(181) levels were unchanged (Figure 1M and Supplementary Figure S1A).

Finally, to directly assess fibrillar tau aggregates, we performed transmission electron microscopy of the hippocampal CA1 pyramidal cell layer. Fibrillar structures with diameters below 20 nm, within the reported size range of tau filaments, were detected in Atg7 cKO x rT2/T2 mice, whereas such structures were rare in rT2/T2 mice (Figure 1N), providing ultrastructural evidence that autophagy deficiency promotes tau fibrillar aggregation.

Collectively, these findings demonstrate that autophagy deficiency accelerates the accumulation of insoluble p-tau and promotes tau aggregate formation in vivo.

### Autophagy deficiency alters phospho-proteome in a tauopathy mouse brain

To investigate how autophagy deficiency affects tau phosphorylation and phosphosignaling in tauopathy, we performed phosphoproteomic analysis of cortical tissue from 6-month-old male rT2/T2 and Atg7 cKO x rT2/T2 mice.

Analysis of tau-derived phosphopeptides revealed that most p-tau peptides exhibited a trend toward increased abundance in Atg7 cKO x rT2/T2 mice, although these changes did not reach statistical significance (Figure 2A). Nevertheless, this overall shift is consistent with the increased accumulation of p-tau observed by immunohistochemistry and biochemical analyses. In contrast, the phosphopeptide containing p-tau(T231) was significantly reduced in Atg7 cKO x rT2/T2 mice (p = 0.0039; Figure 2A), consistent with the reduced p-tau(T231) immunoreactivity and decreased sarkosyl-soluble p-tau(T231) levels observed in these animals.

**Figure 2.**
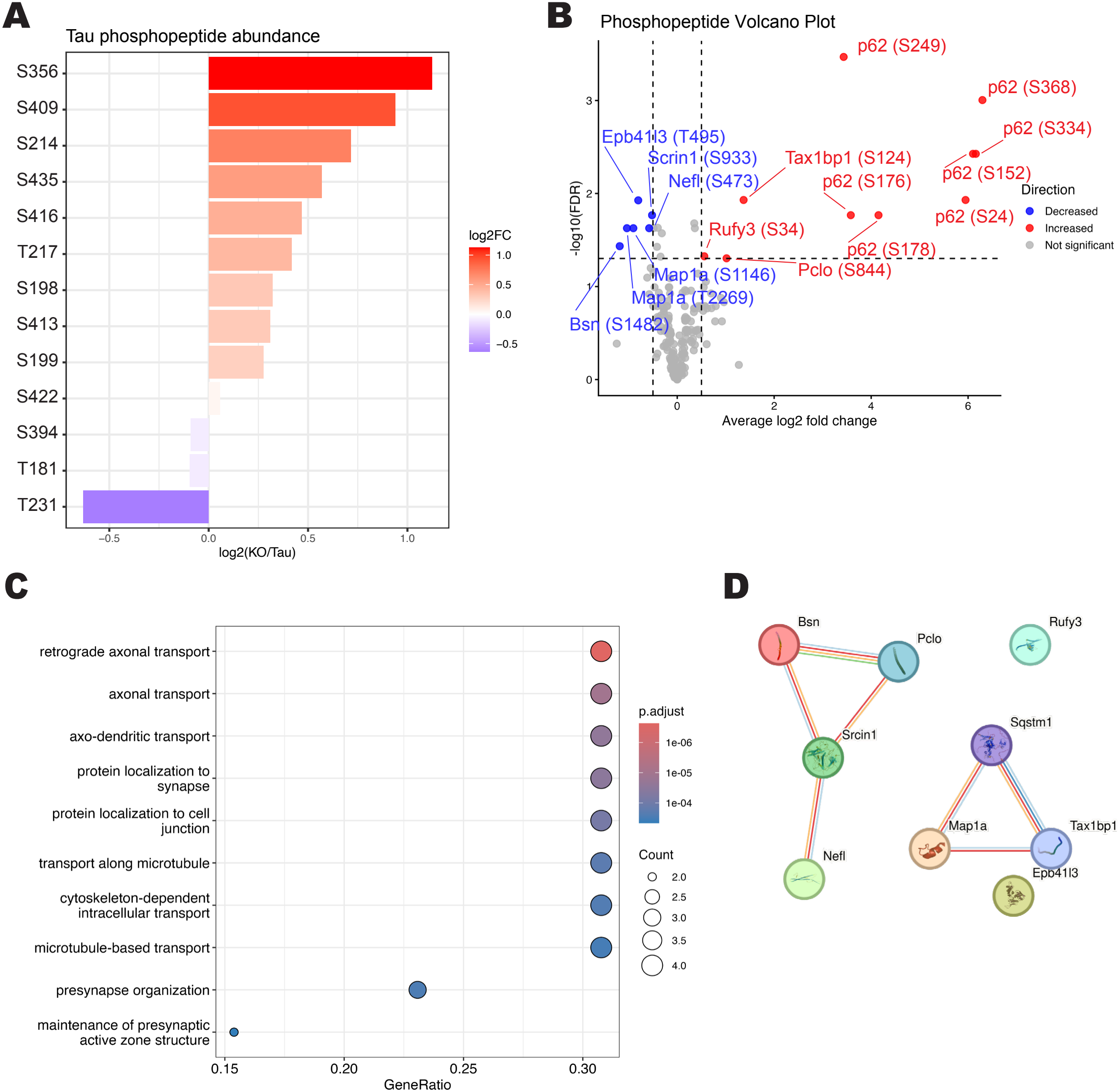
Phosphoproteomic alterations induced by autophagy deficiency in tauopathy mice. Cortical tissues from 6-month-old male rT2/T2 and Atg7 cKO x rT2/T2 mice were subjected to phosphopeptide enrichment followed by LC-MS/MS analysis. **A**: Relative abundance of phosphorylated tau peptides in Atg7 cKO x rT2/T2 mice compared with rT2/T2 mice, presented as log2 fold change [log2(KO/Tau)]. Tau phosphopeptides exhibiting increased abundance are shown in red and decreased abundance in blue. **B**: Volcano plot of quantified phosphopeptides. The x-axis shows average log2 fold change, and the y-axis shows -log10(FDR). Phosphopeptides meeting the significance criteria (FDR < 0.05 and |log2FC| > 0.5) are highlighted in red (increased abundance) or blue (decreased abundance), whereas non-significant phosphopeptides are shown in gray. Selected phosphopeptides are labeled. **C**: Gene Ontology (GO) Biological Process enrichment analysis of proteins corresponding to significantly altered phosphopeptides (FDR < 0.05). Dot size represents the number of proteins associated with each GO term, and color indicates the adjusted p-value. **D**: STRING protein-protein interaction network generated from proteins corresponding to significantly altered phosphopeptides (FDR < 0.05). Nodes represent proteins and edges indicate known or predicted functional associations.

Beyond tau phosphopeptides, phosphoproteomic profiling quantified 212 phosphopeptides in total. Applying thresholds of |log2FC| > 0.5 and FDR < 0.05 identified 16 differentially abundant phosphopeptides, including 10 increased and 6 decreased phosphopeptides in Atg7 cKO x rT2/T2 mice compared to rT2/T2 mice (Figure 2B). Among the most significantly altered phosphopeptides were multiple phosphorylation sites derived from the selective autophagy receptors p62 and TAX1BP1, whereas phosphopeptides from MAP1A and other neuronal structural proteins were decreased. These findings indicate modulation of autophagy- and cytoskeleton-associated proteins following autophagy deficiency.

To identify biological processes associated with altered phosphosignaling, Gene Ontology (GO) enrichment analysis was performed using proteins corresponding to phosphopeptides with FDR < 0.05. Thirteen unique proteins were identified and showed significant enrichment for pathways related to neuronal transport and synaptic organization (Figure 2C). These enrichments were primarily driven by MAP1A, BSN (Bassoon), NEFL, and RUFY3. Consistent with the GO analysis, STRING network analysis identified two major clusters corresponding to presynaptic cytoskeletal proteins and autophagy/phagophore assembly proteins (Figure 2D). Together, these results suggest that autophagy deficiency alters phosphosignaling pathways associated with neuronal connectivity in rT2/T2 tau mice.

### Autophagy deficiency has a limited impact on tau pathology in female tauopathy mice

To investigate sex-dependent effects of autophagy deficiency on tau pathology, we performed p62 and p-tau immunostaining as well as sarkosyl fractionation of brain homogenates from 6-month-old female rT2/T2 and Atg7 cKO x rT2/T2 mice. Similar to male mice, robust p62 accumulation confirmed effective autophagy deficiency in female Atg7 cKO x rT2/T2 brains (Figure 3A). p-tau(S202/T205) immunofluorescence intensity was significantly increased in both the cortex and hippocampus of Atg7 cKO x rT2/T2 mice compared with rT2/T2 mice (Figure 3A-C). In addition, the NFT-like area in the hippocampal CA1 region increased in Atg7 cKO x rT2/T2 mice (Figure 3C). In contrast to male mice, p-tau(T231) immunofluorescence intensity was comparable between female rT2/T2 and Atg7 cKO x rT2/T2 mice (Figure 3D-F). Likewise, the NFT-like area detected by p-tau(T231) immunostaining did not differ between genotypes, suggesting that autophagy deficiency has a limited effect on p-tau(T231) pathology in female mice.

**Figure 3:**
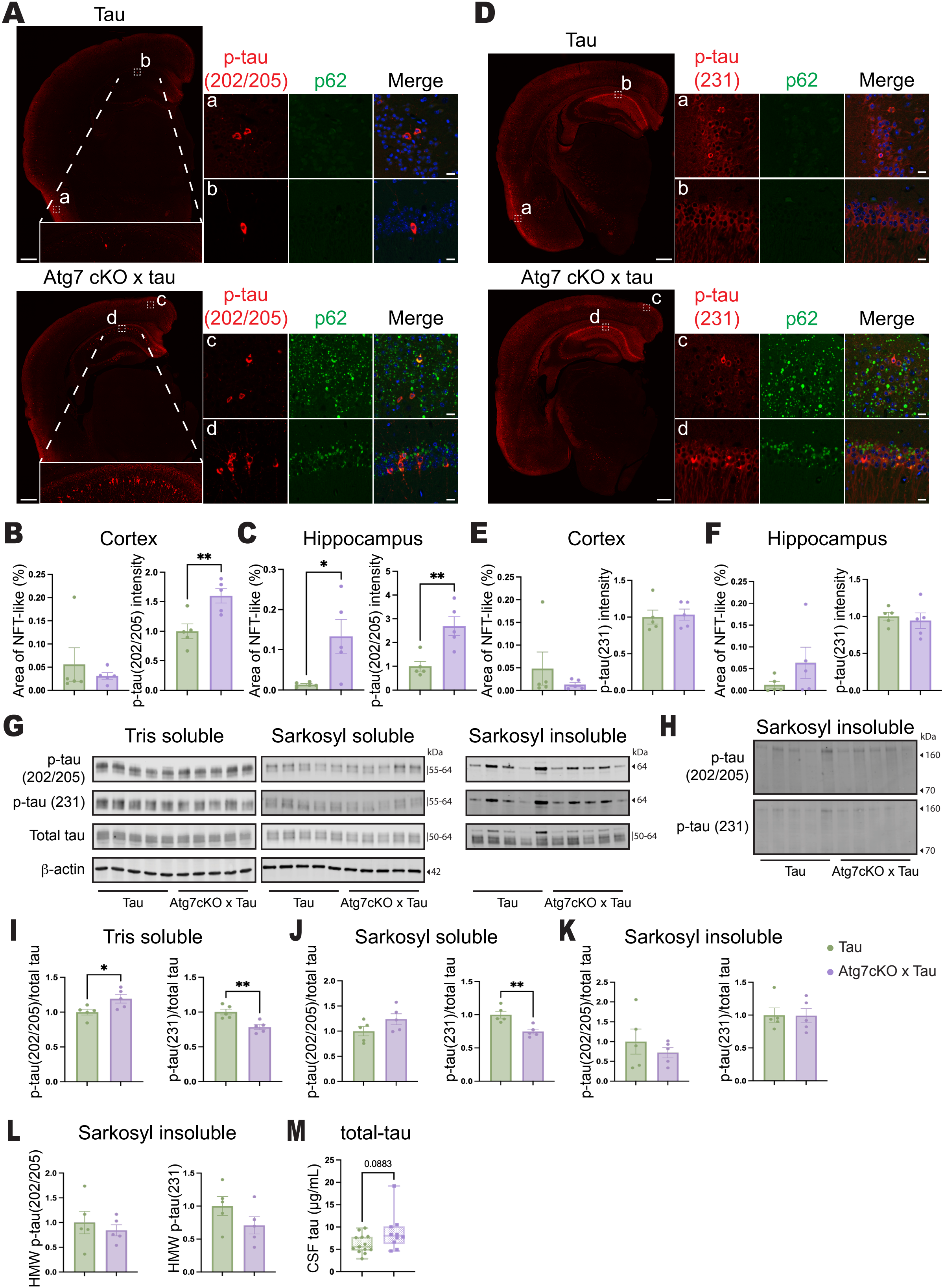
Autophagy deficiency has a limited impact on tau pathology in female mice. Female rT2/T2 and Atg7 cKO x rT2/T2 mice were analyzed at 6 months of age. **A**: Immunofluorescence staining for p-tau(S202/T205) and p62 in the cortex (a,c) and hippocampus (b,d). Nuclei were counterstained with Hoechst 33342 (blue). Scale bars: 500 µm in whole-brain images, 20 µm in higher-magnification images. **B-C**: Quantification of p-tau(S202/T205)-positive NFT-like area (%) and immunofluorescence intensity in the cortex (B) and hippocampus (C). **D**: Immunofluorescence staining for p-tau(T231) and p62 in the cortex (a,c) and hippocampus (b,d). Nuclei were counterstained with Hoechst 33342 (blue). Scale bars: 500 µm in whole-brain images, 20 µm in higher-magnification images. **E-F**: Quantification of p-tau(T231)-positive NFT-like area (%) and immunofluorescence intensity in cortex (E) and hippocampus (F). **G-H**: Western blots of tris-soluble, sarkosyl-soluble, and sarkosyl-insoluble fractions probed for p-tau(S202/T205), p-tau(T231), and total tau. **I-L**: Quantification of p-tau(S202/T205)/total tau and p-tau(T231)/total tau ratios in the tris-soluble (I), sarkosyl-soluble (J), and sarkosyl-insoluble (K) fractions, as well as HMW tau species detected in the sarkosyl-insoluble fraction (L). M: Total tau concentration (µg/mL) in CSF from female rT2/T2 and Atg7 cKO x rT2/T2 mice. One outlier was excluded from Atg7 cKO x rT2/T2 group using the ROUT method (Q = 1%). Data are shown as mean ± SEM and represent n=5 animals per genotype, unless otherwise indicated. For panel M, n = 10-13 mice per genotype. Statistical analyses were performed using a Welch’s t-test or Mann-Whitney test with significance levels of: *p < 0.05; **p < 0.01.

The p-tau(S202/T205)/total tau ratio was increased in the Tris-soluble fraction of Atg7 cKO x rT2/T2 brains, consistent with the increased p-tau(S202/T205) immunostaining observed in female mice (Figure 3I). Similar to male mice, autophagy deficiency reduced the p-tau(T231)/total tau ratio in the sarkosyl-soluble fraction (Figure 3J). In contrast, levels of monomeric and HMW p-tau(S202/T205) and p-tau(T231) in the sarkosyl-insoluble fraction were unchanged between genotypes (Figure 3G,H,K,L).

Analysis of CSF showed comparable levels of total tau and p-tau(181) between female rT2/T2 and Atg7 cKO x rT2/T2 mice. In contrast, CSF p-tau(217) levels were significantly reduced in Atg7 cKO x rT2/T2 mice, suggesting a sex-dependent effect of autophagy deficiency on extracellular tau species (Figure 3M and Supplementary Figure S1B). Collectively, these findings indicate that autophagy deficiency has a weaker effect on tau pathology in female than in male tauopathy mice.

### Autophagy deficiency increases astrogliosis, reduces spine density, and drives brain atrophies

In addition to the two major neuropathological hallmarks of AD, Aβ plaques and NFTs, neuroinflammation is a prominent pathological feature of the disease (Chen & Yu, 2023). Microglia and astrocytes are key mediators of neuroinflammatory responses in AD. Because autophagy deficiency exacerbated tau pathology in tau transgenic mice, we next assessed neuroinflammation by immunostaining for the microglial marker Iba1 and the astrocytic marker GFAP in WT, Atg7 cKO, rT2/T2, and Atg7 cKO x rT2/T2 mice at 6 months of age.

Iba1 immunoreactivity was largely comparable among genotypes in both male and female mice (Figure 4A,B). In contrast, GFAP signals were significantly increased in male rT2/T2 and Atg7 cKO x rT2/T2 mice compared with WT and Atg7 cKO controls, except for the comparison of WT to rT2/T2 mice in the hippocampus (Figure 4C). This suggests that expression of P301L human tau induces astrogliosis. Interestingly, in female mice, GFAP levels in rT2/T2 brains were comparable to those in WT and Atg7 cKO controls, whereas GFAP immunoreactivity was specifically elevated in Atg7 cKO x rT2/T2 mice (Figure 4D). These findings suggest that astrocytic responses to tau pathology differ between male and female mice and further indicate that autophagy deficiency promotes astrogliosis in female tauopathy mice.

**Figure 4:**
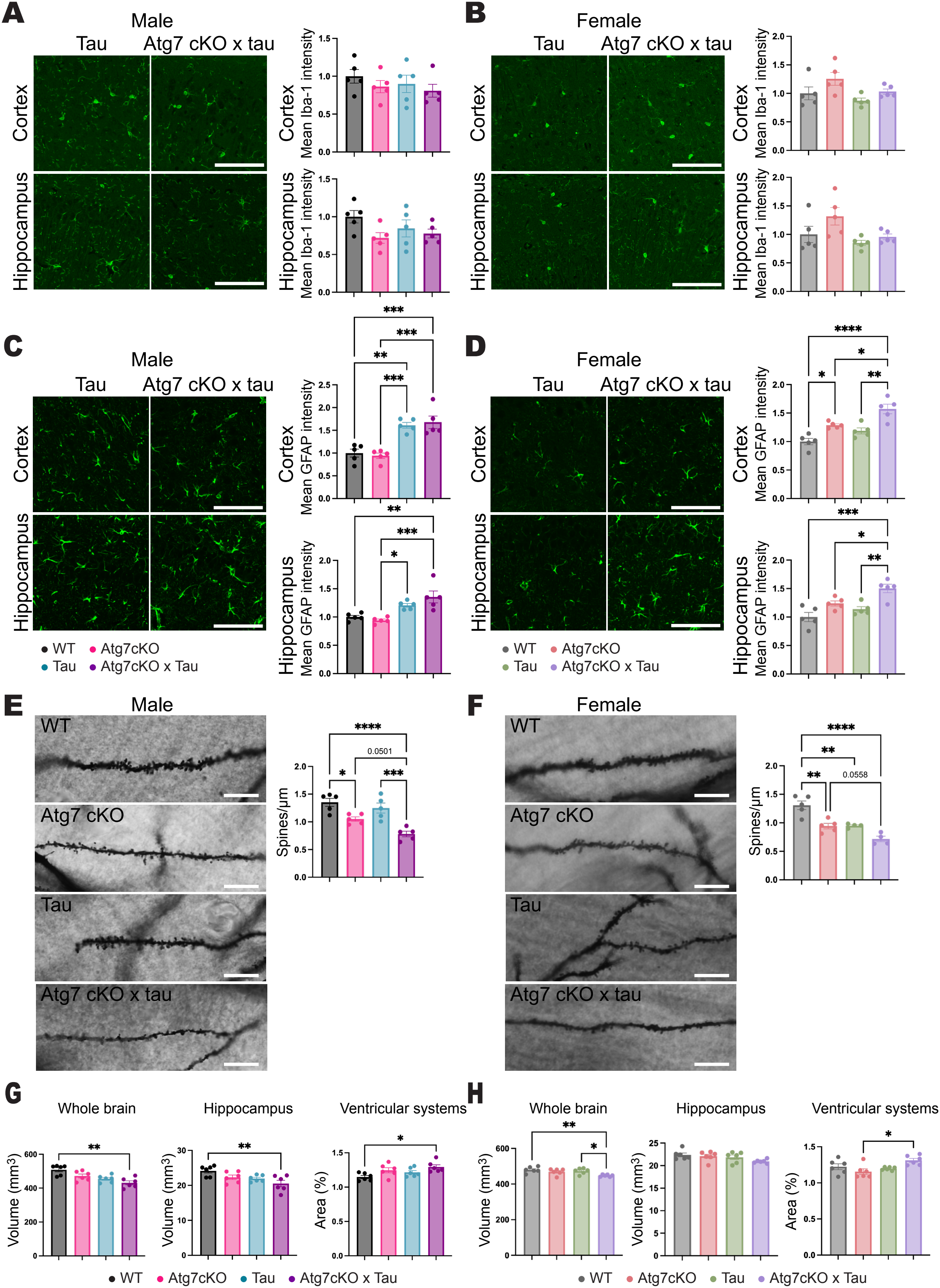
Autophagy deficiency in tauopathy mice increases astrogliosis, reduces dendritic spine density, and drives brain atrophies. A, B: Brain sections of 6-months-old male (A) and female (B) WT, Atg7 cKO, rT2/T2, and Atg7 cKO x rT2/T2 mice were stained for Iba1 to visualize microglia in the cortex (upper panels) and hippocampus (lower panels). Representative images are shown for rT2/T2 and Atg7 cKO x rT2/T2 mice. Quantification of mean Iba1 immunofluorescence intensity in the cortex and hippocampus is shown on the right (n = 5). Scale bars, 100 μm. **C, D:** Brain sections of 6-months-old male (C) and female (D) WT, Atg7 cKO, rT2/T2, and Atg7 cKO x rT2/T2 mice were stained for GFAP to visualize astrocytes in the cortex (upper panels) and hippocampus (lower panels). Representative images are shown for rT2/T2 and Atg7 cKO x rT2/T2 mice. Quantification of mean GFAP immunofluorescence intensity in the cortex and hippocampus is shown on the right (n = 5). Scale bars, 100 μm. **E, F:** Dendritic spines in the hippocampal stratum radiatum of male (E) and female (F) WT, Atg7 cKO, rT2/T2, and Atg7 cKO x rT2/T2 mice were visualized by Golgi-Cox staining. Spine density was quantified using ImageJ. One outlier was excluded from the female rT2/T2 group using the ROUT method (Q = 1%) (n = 4-5). Scale bars, 10 μm. **G, H:** Brain volumes were quantified by ex vivo MRI in male (G) and female (H) WT, Atg7 cKO, rT2/T2, and Atg7 cKO x rT2/T2 mice. Whole-brain volume, hippocampal volume, and ventricular volume as a percentage of whole-brain volume were determined by atlas-based segmentation (n = 6). Data are shown as mean ± SEM and represent. Statistical analysis was performed using ordinary One-way ANOVA followed by Tukey’s multiple comparison test or Kruskal-Wallis followed by Dunn’s multiple comparison test with significance levels of: *p < 0.05; **p < 0.01; ***p < 0.001; **** p < 0.0001.

Synaptic loss is another pathological hallmark of AD. To investigate the impact of autophagy deficiency on synaptic integrity, we performed Golgi staining and quantified dendritic spine density in the hippocampal stratum radiatum. In male mice, dendritic spine density was significantly reduced in Atg7 cKO and Atg7 cKO x rT2/T2 mice compared with WT controls, whereas rT2/T2 mice showed no change (Figure 4E). In female mice, both autophagy deficiency and P301L tau expression resulted in significant reduction of dendritic spine density (Figure 4F). These findings suggest that autophagy deficiency impairs synaptic integrity in both sexes, while the effect of P301L tau expression on dendritic spines is more pronounced in females. Notoriously, the combination of autophagy deficiency and tau pathology caused the most drastic reduction in spine density in male and female mice.

We next assessed structural brain alterations using ex vivo MRI. In male mice, whole-brain and hippocampal volumes were significantly reduced in Atg7 cKO x rT2/T2 mice compared with WT controls (Figure 4G). In female mice, whole-brain volume was reduced in Atg7 cKO x rT2/T2 mice compared with WT and rT2/T2 mice, whereas hippocampal volumes were comparable among genotypes (Figure 4H). Notably, the reduction in whole-brain volume was more pronounced in male Atg7 cKO x rT2/T2 mice than in their female counterparts (−15.23% versus −6.82%), consistent with the stronger effect of autophagy deficiency on tau pathology observed in males. In addition, the ventricular-to-brain volume ratio was significantly increased in male Atg7 cKO x rT2/T2 mice (Figure 4G), in concordance with the presence of brain atrophy. Together, these findings indicate that autophagy deficiency together with tau pathology cause structural brain abnormalities, with more pronounced effects observed in males.

### Autophagy deficiency impairs contextual memory in female tauopathy mice

The enhanced tau pathology and neuroinflammation, reduced spine density, and brain atrophies induced by autophagy deficiency may affect cognitive and behavioral performance in tauopathy mice. To assess these outcomes, we performed a battery of behavioral tests.

In the open-field test, male Atg7 cKO x rT2/T2 mice entered the center area less frequently than rT2/T2 mice, although no difference was observed compared with WT controls (Figure 5A).

**Figure 5:**
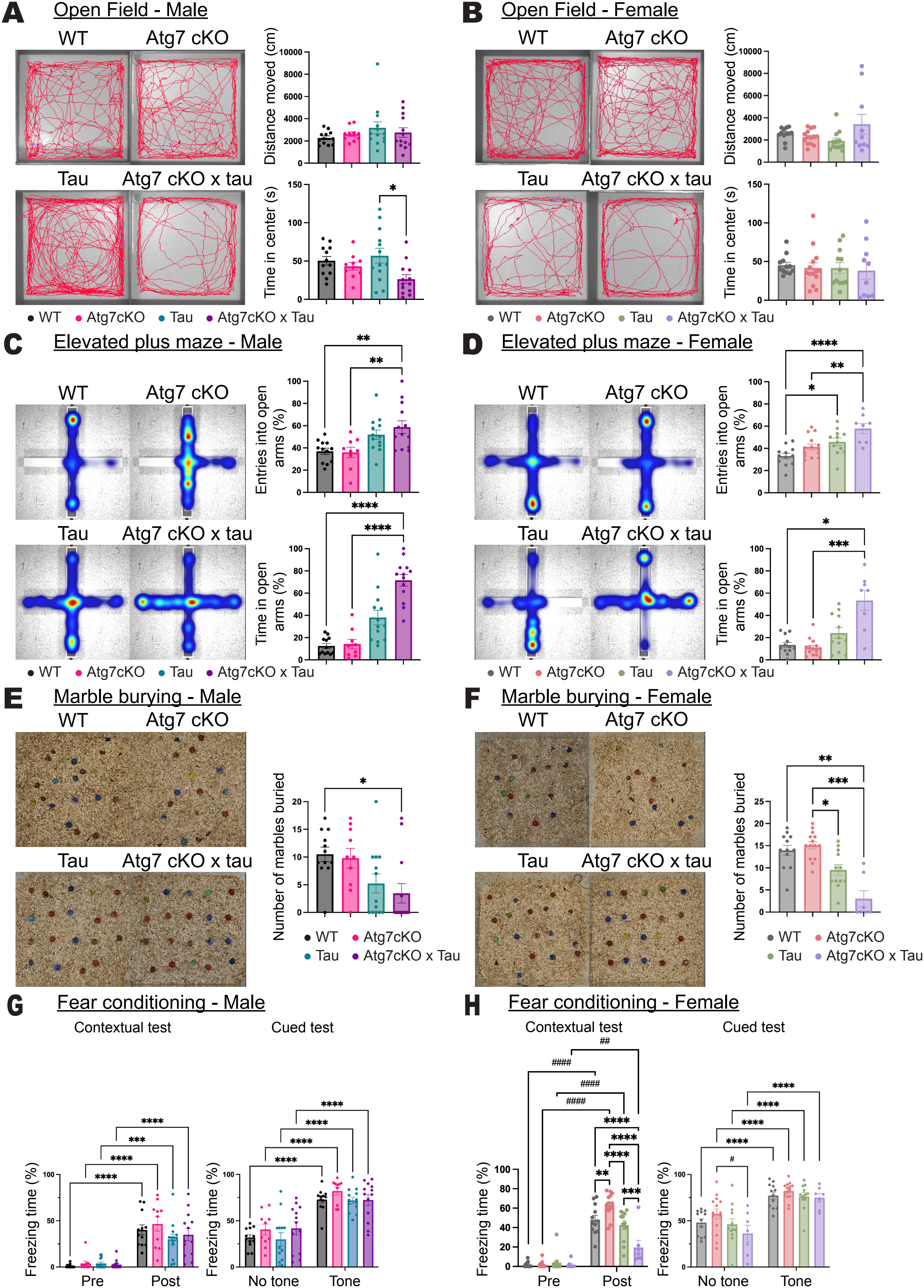
Autophagy deficiency reduces anxiety-like behavior in both sexes and impairs contextual memory in female tauopathy mice. Behavioral assessment of male and female 6- to 8-month-old WT, Atg7 cKO, rT2/T2, and Atg7 cKO x rT2/T2 mice. **A-B:** The performance of male (A) and female (B) mice in the OF test was evaluated for distance moved (cm) and time spent in the center (s) (n=10-13 males; n=10-14 females). Statistical analysis was performed using ordinary One-way ANOVA followed by Tukey’s multiple comparison test or Kruskal-Wallis followed by Dunn’s multiple comparison test. **C-D:** The performance of male (C) and female (D) mice in the EPM test was analyzed for the number of entries into open arms (%) and the time spent in the open arms (%). One mouse from the male Atg7 cKO group and one mouse from the female Atg7 cKO x rT2/T2 group were excluded because they fell from the elevated plus maze during testing (n=9-13 males; n=8-14 females). Statistical analysis was performed using ordinary One-way ANOVA followed by Tukey’s multiple comparison test or Kruskal-Wallis followed by Dunn’s multiple comparison test. **E-F:** The performance of male (E) and female (F) mice in the marble burying test was evaluated as the number of marbles buried (n=10-13 males; n=7-14 females). Statistical analysis was performed using Kruskal-Wallis followed by Dunn’s multiples comparison test. **G-H**: The performance of male (G) and female (H) mice in the FC test was analyzed as the context-associated freezing time (%) (left of each image) before training (Pre) and 24h after training (Post) in the same cage, and as the cued-associated freezing time (%) (right of each image) before tone presentation (No tone) and during tone presentation (Tone) in a different cage context 48 h after training (n=10-13 males; n=7-14 females). Statistical analysis was conducted using two-way ANOVA followed by Tukey’s multiple comparisons test or Šídák’s multiple-comparisons test. Data are shown as mean ± SEM. Significance levels: *p < 0.05; **p < 0.01; ***p < 0.001; **** p < 0.0001.

To determine whether the reduced exploratory behavior observed in male Atg7 cKO x rT2/T2 mice reflected increased anxiety, we performed the elevated plus maze test. However, both male and female Atg7 cKO x rT2/T2 mice entered more frequently and spent more time in the open arms than WT and Atg7 cKO mice (Figure 5C,D). Furthermore, the number of buried marbles was reduced in Atg7 cKO x rT2/T2 mice (Figure 5E,F). This together confirms a reduced anxiety-like behavior in Atg7 cKO x rT2/T2 mice.

In the end, memory function was assessed using the fear-conditioning test. In male mice, no significant differences were detected among genotypes in either contextual or cued fear conditioning, indicating preserved memory function in rT2/T2 and Atg7 cKO x rT2/T2 mice at this age (Figure 5G). In contrast, female Atg7 cKO x rT2/T2 mice exhibited significantly reduced freezing behavior during the contextual test, whereas performance in the cued test was unchanged (Figure 5H).

Collectively, these behavioral analyses reveal reduced anxiety-like behavior in Atg7 cKO x rT2/T2 mice of both sexes and indicate a female-specific impairment in contextual memory.

## Discussion

Autophagy is impaired in the brains of AD patients, leading to accumulation of toxic protein aggregates, potentially including hyperphosphorylated tau species. To examine the interplay between autophagy dysfunction and the development of tau pathology, we crossed rT2/T2 mice expressing human P301L tau with Atg7 cKO mice, generating a new model in which autophagy is selectively disrupted in excitatory neurons expressing P301L tau. At 6 months of age, autophagy deficiency in excitatory neurons exacerbated tau pathology in male tau transgenic mice, as assessed by immunostaining and Western blot of p-tau(S202/T205) and p-tau(T231). Furthermore, autophagy deficiency promoted a shift of tau toward insoluble species, which resulted in a drastic intracellular relocation of p-tau(T231) away from the neurites and towards the cell soma. This highlights the importance of functional autophagy in the clearance of pathological, phosphorylated tau species. Consistent with these findings, we detected increased levels of HMW p-tau species up to 160 kDa and observed fibrillar structures by electron microscopy in male Atg7 cKO x rT2/T2 mice. Although the molecular composition of these fibrils cannot be determined by conventional electron microscopy alone, their presence is consistent with the increased burden of insoluble tau detected by immunohistochemistry and biochemical analyses. Notably, the fibrillar structures observed in our model appeared less organized than the highly ordered filaments that comprise human AD NFTs (Price et al., 2025). However, fibrillar structures resembling those observed in Atg7 cKO x rT2/T2 mice have also been reported in P301S tau transgenic mice, in which abundant tau filaments are detectable by electron microscopy (Allen et al., 2002). The less organized appearance of the fibrils observed in our study may reflect a different stage of tau aggregation compared with mature human NFTs. Additionally, similar HMW p-tau species have been reported in postmortem AD brains (Zhou et al., 2018), suggesting that tau species accumulating in our model may be relevant to human disease.

p62-positive inclusions that are known to occur in autophagy-deficient mice partially colocalized with phosphorylated tau, supporting an important role of autophagy in the clearance of p-tau and indicating that p-tau species can become incorporated into p62-containing inclusions, a characteristic feature of autophagy-deficient cells (Masaaki Komatsu et al., 2006; Masaaki Komatsu et al., 2007; Pankiv et al., 2007). Interestingly, the majority of p62 inclusion bodies did not colocalize with p-tau. One possible explanation is the difference in the timing of p62 and tau accumulation. In Atg7-deficient mice, p62 accumulates rapidly from approximately 2 months of age, whereas substantial p-tau accumulation in Atg7 cKO x rT2/T2 mice is first observed around 6 months of age. Consequently, many p62 inclusions may form before the onset of significant tau pathology.

Among the phosphopeptides increased in Atg7 cKO x rT2/T2 mice, several were derived from the selective autophagy receptors TAX1BP1 and p62. Although the phosphorylation sites identified on p62 do not correspond to its best-characterized regulatory phosphosites, the increased abundance of p62-derived phosphopeptides is consistent with the marked accumulation of p62 observed in Atg7-deficient brains. One particularly interesting site was p62(S24), which has been reported to be phosphorylated by cAMP-dependent protein kinase A (PKA) (Kumar, Mills, & Lapierre, 2022). Notably, a previous study using neuron-specific Atg5 cKO mice demonstrated that autophagy deficiency increases levels of PKA regulatory subunits at synapses (Overhoff et al., 2022). Interestingly, tau phosphopeptides containing the PKA-targeted residues S214 and S409 were also increased in Atg7 cKO x rT2/T2 mice (Carlyle et al., 2014; Seward et al., 2013). Together, these observations raise the possibility that altered PKA signaling contributes to both p62 and tau phosphorylation in autophagy-deficient brains. However, because p62 protein levels are markedly elevated in Atg7-deficient brains, it remains unclear whether the observed increase in p62 phosphopeptides reflects increased phosphorylation stoichiometry or simply increased p62 abundance.

In addition to selective autophagy receptors, we identified reduced phosphorylation of several proteins associated with neuronal transport and synaptic organization, including MAP1A, BSN (Bassoon), NEFL, and RUFY3. Consistent with these findings, Atg7 deletion reduced dendritic spine density in the hippocampus, suggesting impaired synaptic integrity. Although the functional significance of the identified phosphosites remains unclear, these results indicate that autophagy deficiency alters phosphosignaling pathways involved in neuronal and synaptic homeostasis.

Among these proteins, the presynaptic scaffolding protein Bassoon is of particular interest because of its reported roles in both autophagy and tau pathology. Bassoon has been identified as an interactor of HMW tau seeds and has been shown to promote tau propagation and neurotoxicity in tauopathy models (Martinez et al., 2022). In addition, Bassoon negatively regulates presynaptic autophagy through its interaction with Atg5 (Okerlund et al., 2017). Although the phosphorylation site identified in our study, BSN S1482, has not been functionally characterized, altered phosphorylation of Bassoon may reflect synaptic and autophagy-related changes associated with Atg7 deficiency. Further studies will be required to determine whether phosphorylation of BSN contributes to the synaptic abnormalities and tau pathology observed in this model. Neuroinflammation is commonly observed in AD brains as well as in tauopathy mouse models, including rTg4510 mice expressing P301L human tau (Chen & Yu, 2023; Wes et al., 2014; Yoshiyama et al., 2007). Wes et al. reported both microgliosis and astrogliosis in rTg4510 mice at 4-6 months of age based on increased expression of inflammatory genes and immunostaining for CD68 and GFAP. However, in our study, Iba1 immunoreactivity was comparable among genotypes, suggesting the absence of overt microgliosis at 6 months of age. In contrast, GFAP immunoreactivity was increased in male rT2/T2 and Atg7 cKO x rT2/T2 mice, whereas in females, increased GFAP staining was observed only in Atg7 cKO x rT2/T2 mice. The discrepancy between our findings and those previously reported for rTg4510 mice may be explained by differences in disease progression, as tau pathology develops earlier and more aggressively in rTg4510 mice than in rT2/T2 mice (Gamache et al., 2019). In addition, differences in genetic background may contribute, as our mice were maintained on a C57BL/6 background, whereas the rTg4510 mice used by Wes et al. were generated on a mixed FVB/N and 129S6 background. Future studies incorporating a broader panel of inflammatory markers will be necessary to fully characterize neuroinflammatory responses in these models.

We observed reduced whole-brain volume and increased ventricular volume in both male and female Atg7 cKO x rT2/T2 mice compared with WT controls, suggesting that the combination of autophagy deficiency and tau pathology promotes structural brain degeneration. Notably, the reduction in whole-brain volume was more pronounced in males than in females, consistent with the greater impact of autophagy deficiency on tau pathology observed in male mice. A limitation of the present study is that neuronal loss was not directly evaluated. Therefore, it remains unclear whether the observed brain atrophy results from neuronal death, loss of neuronal processes, or other structural alterations. Future studies examining neuronal survival and degeneration will be required to clarify the mechanisms underlying brain volume loss in these mice.

Behavioral analyses suggested reduced anxiety-like behavior in both male and female Atg7 cKO x rT2/T2 mice. Importantly, Atg7 deletion alone did not alter anxiety-like behavior, whereas rT2/T2 mice showed only modest changes. Together, these findings suggest that autophagy deficiency enhances the behavioral effects of tau pathology. Interestingly, some Atg7 cKO x rT2/T2 mice remained in the open arms for nearly the entire duration of the elevated plus maze test. While this behavior is consistent with reduced anxiety-like behavior, it may also reflect impaired risk assessment or altered environmental perception.

To determine whether enhanced tau pathology affected memory, we performed fear-conditioning test. Female Atg7 cKO x rT2/T2 mice exhibited impaired contextual fear memory, whereas no genotype-dependent differences were observed in cued fear memory. This dissociation may be explained by the regional distribution of tau pathology. We observed pronounced tau pathology in the hippocampal CA1 region of Atg7 cKO x rT2/T2 mice, and the hippocampus is well established as a critical structure for contextual fear memory (Maren, Phan, & Liberzon, 2013; Phillips & LeDoux, 1992). In contrast, brain regions more directly involved in cued fear memory, particularly the amygdala, appeared less affected. Notably, female Atg7 cKO x rT2/T2 mice still displayed higher freezing responses during contextual testing than before foot-shock exposure, suggesting that fear memory formation was not completely abolished. Nevertheless, the significant reduction in freezing behavior compared with other genotypes indicates impaired contextual memory.

Our study also revealed pronounced sex-dependent effects of autophagy deficiency on tau pathology. In male mice, Atg7 deletion markedly exacerbated tau aggregation, increased insoluble tau species, reduced synaptic density, and promoted brain atrophy. In contrast, the effects of autophagy deficiency on tau aggregation were substantially weaker in female mice. Interestingly, despite the relatively modest effects on tau pathology, female Atg7 cKO x rT2/T2 mice exhibited impaired contextual memory. Moreover, tau expression alone was sufficient to induce astrogliosis in male mice, whereas increased GFAP immunoreactivity in females was only observed in Atg7 cKO x rT2/T2 mice. Together, these findings suggest that the consequences of autophagy deficiency are sex dependent and that the burden of insoluble tau pathology alone may not fully predict functional outcomes. Rather, a combination of tau pathology, neuroinflammatory responses, and synaptic alterations is likely to contribute to neuronal dysfunction. A limitation of the present study is that neuronal function was not directly assessed. Future studies incorporating electrophysiological analyses may provide further insight into how autophagy deficiency affects neuronal circuit function and cognition in a sex-dependent manner.

In summary, autophagy deficiency exacerbated tau pathology by promoting accumulation of insoluble tau species, altering phosphosignaling pathways related to neuronal transport and synaptic organization, and enhancing pathological and behavioral abnormalities in tauopathy mice. Importantly, these effects of autophagy deficiency were strongly influenced by sex, highlighting distinct relationships between tau pathology and functional outcomes in male and female mouse brains. Collectively, these findings support a protective role for autophagy in the progression of tauopathy in vivo.

## Acknowledgements

We thank Michael Koob and Karen Ashe at the University of Minnesota for providing rT2/T2 mice, and The Jackson Laboratory for providing the 129S6.Cg-Tg(Camk2a-tTA)1Mmay/JlwsJ mouse strain (Stock No. 016198). We also thank the Electron Microscopy Facility (EMil) at Huddinge Hospital and Karolinska Experimental Research and Imaging Centre (KERIC) for technical support.

We are grateful for financial support from the TOYOBO Biotechnology Foundation (MS), Stiftelsen Maja & J.P. Åhlén (MS), Petrus och Augusta Hedlunds Stiftelse (MS), the Strategic Research Program in Neuroscience (StratNeuro) (MS), the Foundation for Geriatric Diseases at Karolinska Institutet (MS), the Loo and Hans Osterman Foundation (MS), Stiftelsen för Gamla Tjänarinnor (MS, PN), the KI Research Foundation (MS, PN), Gun & Bertil Stohnes Stiftelse (MS, PN), Lindhés Advokatbyrå AB (MS), and Demensfonden (MS). We also thank the following financial support; Hållsten Research Foundation (PN), Swedish Research Council (PN), Swedish Brain foundation (PN), CureAlz foundation (PN), Torsten Söderberg Foundation (PN), Sonja Leikrans donation (PN), The Erling-Persson Family Foundation (PN), Alzheimerfonden (PN), the private initiative Innovative ways to fight Alzheimer´s disease - Leif Lundblad Family and others (PN). The funding agencies were not involved in the design or interpretation of the study.

---

**Figure S1. Reduced CSF p-tau(217) levels in female Atg7 cKO x rT2/T2 mice. A-B**: Concentrations of p-tau(217) and p-tau(181) in CSF from male (A) and female (B) rT2/T2 and Atg7 cKO x rT2/T2 mice. One outlier was excluded from the male and female rT2/T2 groups for p-tau(181) analysis, and two outliers were excluded from the male rT2/T2 group for p-tau(217) analysis using the ROUT method (Q = 1%). Data are presented as mean ± SEM (n = 11-13 males; n = 10-12 females). Statistical significance was assessed using Welch’s t-test or the Mann-Whitney test. **p < 0.01.

