## Supplementary figures and images for "Autophagy deficiency aggravates tau pathology and leads to formation of tau fibrils, atrophies and memory impairment"

### Supplementary Figure 1

#### Figure S1

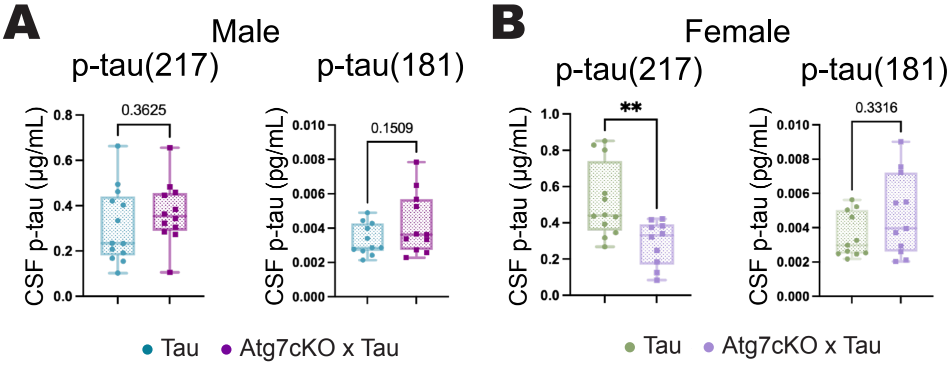

A
Male
p-tau(217)
CSF p-tau (µg/mL)
0.8
0.6
0.4
0.2
0.0
0.3625
p-tau(181)
CSF p-tau (pg/mL)
0.010
0.008
0.006
0.004
0.002
0.000
0.1509
Tau
Atg7cKO x Tau
B
Female
p-tau(217)
CSF p-tau (µg/mL)
1.0
0.8
0.6
0.4
0.2
0.0
**
p-tau(181)
CSF p-tau (pg/mL)
0.010
0.008
0.006
0.004
0.002
0.000
0.3316
Tau
Atg7cKO x Tau
